# Ranking inaccurate citations with a small decision model

**DOI:** 10.64898/2026.12.14.773810

**Authors:** Mikko Varonen

## Abstract

**Motivation:** Studies across fields of science find that about one citation in five does not support the claim it is cited for. Recent tools that compare citing sentences with the cited works ask a large generative model for a verdict on each citation. Decision models, small models trained to return the probability of yes to a fixed question, offer a faster alternative.

**Results:** We built CiteTriage, which fetches each cited work’s abstract and open-access full text and asks a decision model of 4.5 billion parameters whether the citing sentence claims more than the cited text shows. We measured how well its score ranks 2,225 citations labelled by people in the Citation-Integrity dataset. The AUC was 0.803, and 0.772 on the dataset’s held-out test split. Larger decision and generative models given the same input scored at most 0.03 higher. The model reads a citation in 0.18 s on one consumer graphics card, and a preprint takes a median of 35 s from start to report. A small decision model ranks a manuscript’s citations nearly as well as much larger models, fast enough to run on the author’s own computer.

**Availability and implementation:** https://github.com/CiteTriage/CiteTriage (AGPL-3.0-or-later); the version used is archived at https://doi.org/10.5281/zenodo.25186263.

## Introduction

A citation shows where the support for a claim can be found. When the cited work does not support the claim, the error can spread: later papers cite the claim, and it gains an authority that the evidence never gave it [1]. Quotation errors, in which a reference does not support the claim it is cited for, are common in medical journals. A 2015 meta-analysis found them in a quarter of quotations, about half of them serious [2], and its 2025 update found them in one in six, with no improvement over time [3]. Outside medicine, studies of general science journals [4] and of marine biology [5] found that about a quarter of citations did not clearly support their claims. When 2,648 authors across disciplines judged a citation of their own work, they found one in six inaccurate, with no significant difference between fields [6].

Reviewers spend their time on a manuscript’s argument and methods, with little left for the dozens of works in its reference list [7], and the number of articles grows faster than the number of scientists [8]. Many citations do not come from the cited work at all: from how misprints spread between reference lists, M. V. Simkin and V. P. Roychowdhury [9] estimated that about four in five are copied from other papers’ lists. The author is best placed to read the cited works against the claims they support: before submission, the works are at hand and a wrong citation can still be fixed.

Language models brought wide attention to citation checking when they began to cite works that do not exist [10], and tools now check that each reference exists [11]. This work is about a harder case, a real paper cited for something it does not show. Recent tools for this case share one design: find the citing sentences, fetch each cited work, and have a large language model judge the sentence against it. RefVerifier [12], the tool closest to ours, has a cloud model read each cited paper’s open-access full text against the claim and give one of four verdicts with a justification, at a median of about ten minutes per manuscript. DeepSciVerify [13], BibAgent [14] and RefLens [15] also use cloud models. SemanticCite [16] and sciwrite-lint [17] run on the user’s computer, with generative models of 4 and 8 billion parameters; sciwrite-lint reports up to 30 minutes for a paper’s first run. Each of these tools writes a verdict and a justification for every citation, which takes one call to a generative model per citation. Some add a score or sort their report by verdict, but none we found reports how well its order puts the inaccurate citations first. A related line of work scores whether a citation is relevant to its context, to screen papers for editors or to find paper-mill products [7], [18].

Small open models have also been trained for one narrow job: answering a fixed yes-or-no question about a text. Their makers call them decision models. A decision model reads its input once and returns the probability of yes, without generating text [19]. In 2024, MiniCheck, a model of 770 million parameters trained to say whether a document supports a sentence, matched GPT-4 on grounding benchmarks at about 400 times lower cost [20]. A public leaderboard, the Decision Index, now ranks about 250 decision models [21]. Several of the tools above already ask their model for a label or a score in a fixed format [7], [16], [18]; a decision model gives the answer directly, as a probability. One pass takes a fraction of a second on a consumer graphics card, and the probabilities of a paper’s citations can be ranked. A ranking also suits labels that people disagree on: three experts grading engineering citations agreed little on the grade (Fleiss’ kappa 0.30) but far more on the order of the citations (Spearman correlations 0.73 to 0.86) [7].

We present CiteTriage, a citation checker built around a decision model. It extracts the citations from a manuscript, finds the cited works’ abstracts and open-access full texts through free public services, and picks the passages of each cited work closest to the citing sentence. A decision model of 4.5 billion parameters then judges whether the sentence claims more than the cited text shows, and CiteTriage ranks the manuscript’s citations by that judgement. The intended user is an author checking a manuscript before submission, who reads the list from the top and stops when the citations stop being worth the time. We measure how well its score ranks citations against human labels, what larger and generative models add, and how long a whole paper takes.

## Methods

### Data

We measured accuracy on Citation-Integrity [22], [23], whose citing sentences come from published biomedical papers and were labelled by people against the full cited papers. We ran CiteTriage on the citing papers and used the 2,225 citations of the dataset’s training and development splits that it extracted and that match a label (821 labelled inaccurate, from 80 cited papers). The 555 citations of its test split (197 inaccurate, from 20 cited papers) were held out and scored once, after the method was fixed. No model was trained: d3-mini and the other models were used as released, and the only values fitted, the cut-off and the calibration of the probabilities shown, were fitted on the training and development splits. Speed, extraction and fetching were measured on preprints from bioRxiv 10k [24], a set of 10,000 bioRxiv preprints posted from 2014 to 2018. Table 1 lists every data set and what it was used for.

**Table 1:** The data sets.

| Data set | What it holds | Used for |
|---|---|---|
| Citation-Integrity, training and development splits | 2,225 citations from biomedical papers, labelled by people; 821 inaccurate, from 80 cited papers | Ranking, other models, time per citation |
| bioRxiv 10k, test split | 100 preprints drawn at random, from 21 subjects | Time per paper |
| bioRxiv 10k, test split | 195 preprints drawn at random | Fetching (Supplementary sec-tion S1) |
| bioRxiv 10k, validation split | 1,988 preprints with hand-made XML, held out from develop-ment | Extraction (Supplementary sec-tion S1) |
| SciCiteVal [25], [26], SciFact [27], [28], SCitance [29], [30] | Claims or citing sentences with artificial errors: changed, negated or paired with an unre-lated text | How far the score carries (Sup-plementary section S3) |

### From manuscript to model input

CiteTriage finds each citing sentence in the manuscript and the entry it cites in the reference list. For each reference, it looks up the abstract and any open-access full text through free public services that need no key, such as Crossref, Europe PMC, OpenAlex and Unpaywall, and checks that each copy it finds is the cited work. An author can also add cited works by hand. Figure 1 (top) shows the stages, and Supplementary section S1 measures the extraction and fetching on bioRxiv preprints.

**Figure 1:**
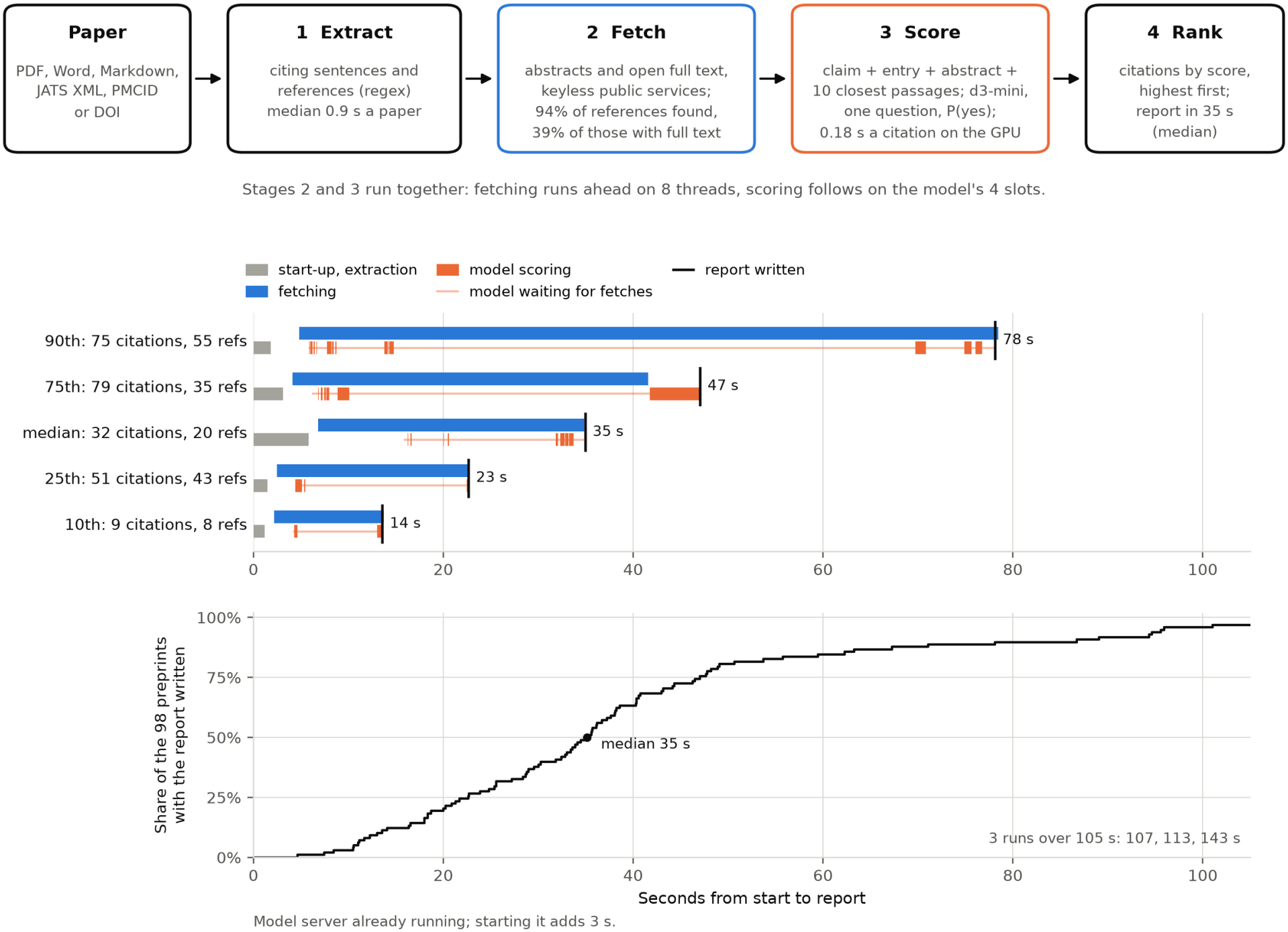
The pipeline and its times on 98 bioRxiv preprints, with an empty cache. Top: the four stages, with medians over the preprints. Middle: five of the preprints, at percentiles of the time from start to report. Bottom: the share of the preprints with the report written by each second. d3-mini on an AMD RX 9070 XT.

Each citation is scored by d3-mini, a decision model of 4.5 billion parameters from the d3 family of the vLLM Semantic Router team, fine-tuned from Qwen3.5-4B and released under the Apache-2.0 licence [19]. d3-mini is quantised to 4 bits and runs on the user’s computer in the llama.cpp server [31]. Its prompt holds the citing sentence, with the cited reference’s marker renumbered [1]; the reference’s entry as the citing paper prints it; and the reference text. The reference text is the cited work’s abstract followed by the ten full-text sentences closest to the claim, or the abstract alone if no full text was found. The ten sentences are chosen with Okapi BM25 [32], which ranks text by the words it shares with the claim. Citations with no reference text, and fragments that are not sentences, such as table rows, are not scored; they are listed apart as not checked.

### Score and ranked list

The prompt ends with one question: “Does the sentence claim something stronger, broader or more specific than what the reference text shows?” The score is d3-mini’s probability of yes. Supplementary section S2 gives the prompt word for word.

A manuscript’s citations are listed by score, each with its claim and the closest passage, so that the user can often judge a citation without opening the cited work. The list shows each score as the probability that the citation is inaccurate. This probability comes from a logistic fit of the labels on the score’s log-odds, made separately for citations read with passages and for citations read on the abstract alone (Supplementary section S2). The fit assumes that 37% of the citations are inaccurate, as in the labelled citations; for a manuscript with fewer, the probabilities shown are too high. The tool runs from the command line, and a web page and an agent skill show the same list. Citations that score below a cut-off are listed apart, as no problem found (Supplementary section S2).

### Ranking

The ranking is measured by the area under the ROC curve (AUC), the chance that a randomly chosen inaccurate citation scores above a randomly chosen accurate one. AUCs were also computed for each kind of inaccurate citation in Citation-Integrity’s labels, against the citations labelled accurate. To see what the full text adds, each labelled citation was also scored with its passages hidden, and the two versions were compared overall and by where the annotators had marked the evidence: in the title or abstract, or only in the body of the cited paper.

Citations of one paper are not independent, so confidence intervals come from a bootstrap by cited paper: each of 2,000 resamples draws 80 cited papers with replacement and keeps all their citations. Differences are taken on the same citations. Repeated runs of one model differ by about 0.002 AUC, so a difference is called measurable when its interval excludes zero and it exceeds 0.002.

### Other models

To see what a larger or different model adds, other models were put in d3-mini’s place on the same inputs. The decision models were the d3 family at six sizes, from 0.6 to 27 billion parameters, and three models from the top of the Decision Index in November 2026: KnowLine 4B and GLiDE 9B, run on the author’s computer, and GLiDE 27B, run on its maker’s service. Three generative language models were given a prompt with the same input and a rubric in place of d3-mini’s question. The rubric gives Citation-Integrity’s definitions of an accurate citation and of its six kinds of inaccurate citation, and asks for the probability, from 0 to 100, that the citation is inaccurate (Supplementary section S2). Qwen3.8-27B, the model the d3 27B was trained from, ran on the author’s computer, quantised to 3 bits, once with its reasoning off and once at low effort. Qwen3.8-2.4T-A95B, the largest Qwen3.8 model, ran at low effort on its maker’s service. Claude Sonnet 5.5 ran at high effort through Claude Code, which adds about 700 tokens of its own instructions to every call.

### Speed

Speed was measured on one consumer computer (AMD RX 9070 XT graphics card, llama.cpp with ROCm). The time per citation is the mean over the 2,225 labelled citations, read one at a time. d3-mini and the d3 27B were also timed on the same computer’s processor alone (6-core AMD Ryzen 5 5600X), on 20 and 17 of the labelled citations. For whole papers, each of the 100 bioRxiv preprints (Table 1) was checked with an empty cache, so that every record was fetched over the network, and timed from starting the check to the finished report.

## Results

### Ranking

On the 2,225 labelled citations, the score’s AUC was 0.803 (95% confidence interval 0.784 to 0.823), and on the 555 of the held-out test split 0.772 (0.720 to 0.827). Shown as a probability, fitted without each citation’s own cited paper, the score matches the labels: over tenths of the list, the probability differs from the share of inaccurate citations by 0.02 on average with passages and 0.05 on the abstract alone, against 0.08 and 0.15 for the raw score.

The score finds some kinds of error better than others (Figure 2, left). Irrelevant citations, where the cited paper is about something else, are found best (AUC 0.92; half of them are in the first 9% of the list). Errors of citation form, where it is unclear which of several references supports the claim, are the largest group and come next (0.81). Oversimplifications, where the cited paper is on the claim’s topic but says less, are found worst (0.67). Citations that the annotators marked as indirect, which Citation-Integrity counts as accurate, score like the other accurate citations.

**Figure 2:**
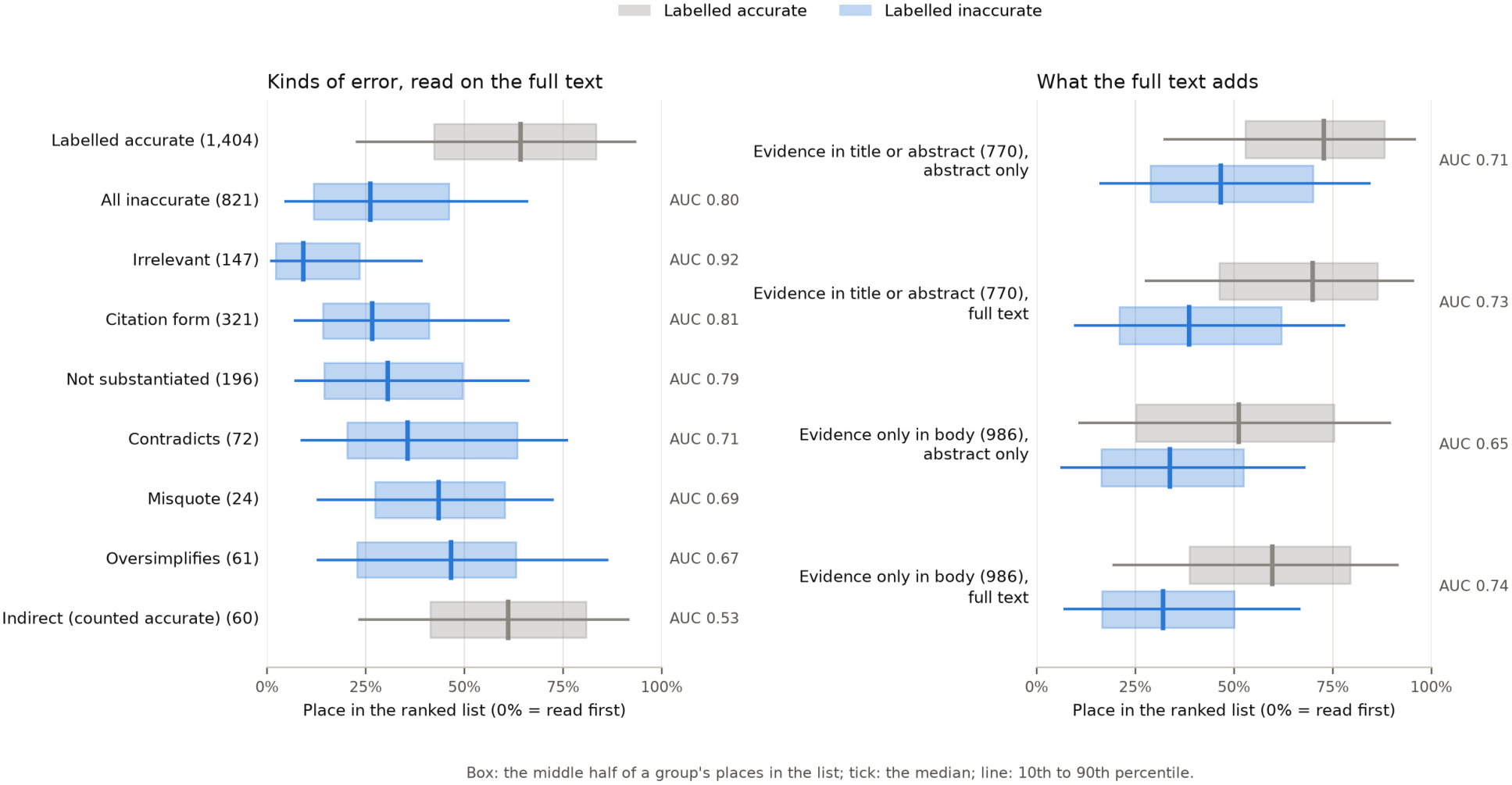
Where the labelled citations fall in the ranked list (0%: read first). Left: kinds of error, read with the full text, with each kind’s AUC against the citations labelled accurate. Right: the 2,205 citations scored with and without the passages, by where the annotators marked the evidence. After Figure 1 of M. Isik and S. Guleryuzlu [7].

On three benchmark sets of artificial errors, written for the sets rather than found in published papers, the score ranked the artificial errors above the correct citations with an AUC of 0.78 on SciCiteVal, 0.93 on SciFact and 0.83 on SCitance. On the items for which RefVerifier published its verdicts, it caught about as many errors as RefVerifier at the same number of false flags (Supplementary section S3).

On the 2,205 citations scored both ways, adding the ten full-text sentences closest to the claim to the abstract raised the AUC from 0.738 to 0.802 (+0.064, 0.048 to 0.079). The gain was largest where the annotators had marked the evidence in the body of the cited paper (Figure 2, right): 0.094 (0.060 to 0.127) for those 986 citations, against 0.026 (0.009 to 0.043) for the 770 whose evidence is in the title or abstract. On the 526 test citations scored both ways, the AUC went from 0.751 to 0.765 (+0.015, −0.013 to 0.049). On 195 bioRxiv preprints, 56% of the scored citations were read on the abstract alone (Supplementary section S1).

### Other models

Figure 3 sets each model’s AUC against its time or cost per citation, and Supplementary section S4 lists the numbers. Size matters most at the small end: d3-nano (2.2 billion parameters) scores 0.154 below d3-mini, and the two smallest d3 models rank citations worse than chance. From 4 to 9 billion parameters, KnowLine 4B and d3-flash are level with d3-mini, and GLiDE 9B scores 0.013 higher (0.001 to 0.025). Both 27-billion-parameter decision models gain measurably, the d3 27B 0.029 (0.016 to 0.041) and GLiDE 27B 0.023 (0.006 to 0.038). The d3 27B takes 1.1 s per citation, six times as long as d3-mini.

**Figure 3:**
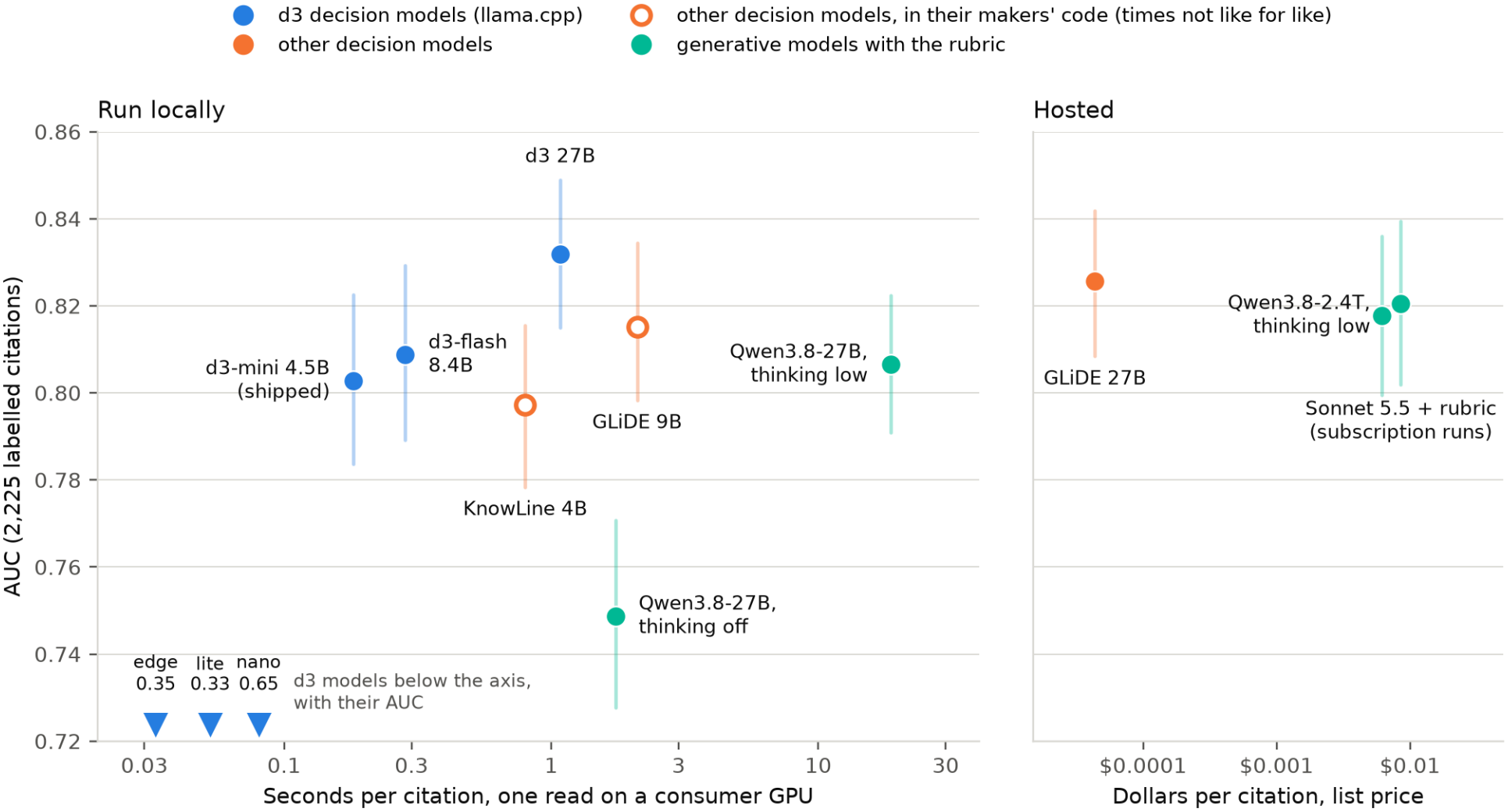
Each model’s AUC on the labelled citations, with its 95% confidence interval, against its time per citation on the author’s graphics card (left) or its cost per citation on a hosted service (right). Supplementary section S4 gives the changes against d3-mini, with paired intervals.

The generative models scored no higher than the 27-billion-parameter decision models, at more time or cost per citation. Qwen3.8-27B was level with d3-mini when it reasoned at low effort, at 100 times d3-mini’s time per citation, and well below it with its reasoning off. Sonnet 5.5 and Qwen3.8-2.4T scored between d3-mini and the d3 27B, with intervals that include both, at 150 to 200 times GLiDE 27B’s cost per citation.

### Speed

d3-mini reads a citation in 0.18 s. On 98 of the 100 preprints (median 59 citations and 43 references), the median time from start to report was 35 s (5 to 143 s; Figure 1). Extraction took a median of 0.9 s. Of the other two, one PDF held no citations CiteTriage could find, and on one the extraction hung and was stopped after 38 minutes. The times depend on the free public services that CiteTriage queries. RefVerifier reports a median of 634 s per manuscript, about 18 times our median, on its testers’ own manuscripts.

## Discussion

A decision model of 4.5 billion parameters gets most of the accuracy these labels can show, at 0.18 s per citation on one consumer graphics card. Larger models add little. The two 27-billion-parameter decision models gain about 0.025 AUC, and two generative models reading the same input, one of them Claude Sonnet 5.5, gain no more. Models of different kinds and from different makers thus end at about the same AUC, 0.82 to 0.83, on this input and these labels. d3-mini is the default because it stays practical without a graphics card. The d3 27B ranks measurably better and, at 1.1 s per citation, is practical on our graphics card too, but on a 6-core processor alone it took 87 s per citation against d3-mini’s 16 s: an hour and a half for a preprint of 59 citations, against a quarter of an hour.

Generative models did no better, in line with earlier work. MiniCheck matched GPT-4 at 770 million parameters [20], and small classifiers fine-tuned for a narrow task beat zero-shot generative models on it [33]. The comparison holds for this input only, the abstract and ten passages; whether a model reading the whole cited paper does better was not tested.

d3-mini runs on the author’s computer, where a draft stays private. On a hosted service, Sonnet 5.5 and Qwen3.8-2.4T cost about 35 to 50 cents for a preprint of 59 citations. A generative verdict on each citation is slow on the author’s computer too: on the same graphics card as d3-mini, Qwen3.8-27B took 100 times as long per citation for the same AUC. CiteTriage checks a preprint in a median of 35 s; RefVerifier reports a median of about ten minutes per manuscript, on other papers. Speed also makes studies across a literature practical. M. Isik and S. Guleryuzlu [7] scored 5,615 citations from 121 engineering articles with a cloud model to ask whether citation quality follows journal prestige; d3-mini scores that many citations in about a quarter of an hour, fetching not counted.

CiteTriage helps the user choose which citations to check; the user decides which are wrong. M. Isik and S. Guleryuzlu [7] make the same case for editors: a reviewer cannot read every cited work of a manuscript, and a score turns that task into checking a small flagged set. A score comes without a justification: it does not say why a citation was flagged, and the passage shown beside it is the user’s only lead. The author before submission has the cited works and can add them, so more of an author’s citations are read with the full text than the fetching alone finds.

### Limitations

Part of the remaining error lies in the labels. Citation-Integrity counts errors of citation form as inaccurate. With them, 37% of the labelled citations are inaccurate; without them, 22%, near the rates in the accuracy studies cited in the Introduction. The annotators agreed only fairly, with kappa 0.18 to 0.31 between pairs of annotators, so some labels are disputable. A model graded against such labels disagrees with them on many citations even if it reads as well as a person. d3-mini is not fine-tuned on these labels, since a model fitted to them learns the annotators’ strictness along with their judgement. In a trial on an earlier version of the pipeline, d3-mini trained on the labelled citations of 54 cited papers scored lower on those of 25 others (AUC −0.011, −0.019 to −0.003). d3-mini’s model card does not name its training data, so we cannot rule out that it, or Qwen3.5-4B, which it was built from, saw Citation-Integrity, public since 2024; the same holds for the larger models compared. The held-out test split guards only against our own tuning. Citation groups are the weak part for the score: a citation in a group of references scores AUC 0.75, against 0.82 for a citation that stands alone, because accurate citations in groups score higher. A claim made with several references is probably only partly supported by any one of them, and labels given per reference cannot grade a method that judges the group.

No labelled dataset covers whole papers. Citation-Integrity labels some of the citations in each citing paper, and other sets pair single claims with single sources, so CiteTriage, like every checker, is graded one citation at a time, although it is used to decide which of a paper’s citations to read first. The labels and the development are biomedical. The literature finds no clear difference between fields in citation accuracy [6], and on SciCiteVal, which includes machine-learning papers, the ranking carried but the cut-off did not. Method papers whose title does not name the method score high when read on the abstract alone, because the abstract describes the method in general and not the use the citing sentence makes of it.

## Conclusion

A decision model of 4.5 billion parameters, reading the abstract and the passages closest to each citing sentence, ranks a manuscript’s citations about as well as much larger models do. On one consumer graphics card it checks a preprint in about half a minute, and the manuscript never leaves the author’s computer.

## Acknowledgements

Claude (Anthropic), mainly Claude Opus 5.5, was used for writing code and for reviewing the manuscript. The author is solely responsible for the content of the paper.

## Funding

This project has received funding from the European Union’s Horizon Europe research and innovation programme under grant agreement HORIZON-HLTH-2021-DISEASE-04 No 101057553 and from the State Research Funds (HUS) in Finland (TYH2024335). The funders were not involved in the design of the study, the collection or analysis of the data, or the writing of the manuscript.

## Conflict of interest

None declared.

## Data availability

All data sets used are public and are cited where they are described (Table 1); they are not redistributed with the code. The scores, model answers and times behind every result, without the text of the papers, are in the code repository, with the scripts that recompute the paper’s numbers and figures from them. The code is released under the AGPL-3.0-or-later licence at https://github.com/CiteTriage/CiteTriage; the version used (1.0.0) is archived at https://doi.org/10.5281/zenodo.25186263.

## Notes

https://doi.org/10.5281/zenodo.25186263

https://github.com/CiteTriage/CiteTriage

### Competing Interest Statement

The authors have declared no competing interest.

