## Supplementary material for "Ranking inaccurate citations with a small decision model"

Mikko Varonen

2026-12-14

### S1 Extraction and fetching

The extraction was measured on bioRxiv 10k [1], whose preprints each come with a JATS XML file made by hand by bioRxiv. Each PDF went through the same steps as in a normal check. The XML, read by the tool’s own JATS parser, gives the true reference entries and the true pairs of reference and citing sentence, in prose only and with citation ranges expanded. Both sides go through the same sentence splitter, so the score measures only what is lost in reading the PDF. An extracted entry counts as found when its words match those of an XML entry (Dice coefficient 0.5 or more, one to one). A citation counts as found when its reference is the matched entry and its sentence shares the content words of the XML sentence (Dice 0.6 or more). The extraction’s faults were found and fixed on the test split, so the test split served as a development set, and the 2,000 preprints of the validation split were held out. Twelve of them took over 600 s to convert and were left out. On the other 1,988, the reference entries scored precision 97.1%, recall 94.8% and F1 95.9, and the citations precision 86.4%, recall 87.4% and F1 86.9: 86.8 on the 1,301 numbered preprints and 86.9 on the 687 author–year ones. No reference list was found in 30 preprints.

The fetching was measured on 195 preprints drawn at random from the test split. Of their 8,332 references, 92.5% were found: 85.5% with an abstract, 5.8% indexed without one and 1.1% as a web page (per-preprint median 96%). A full text was found for 36.8% of all references, which is 39.8% of those found. Of the 13,392 citations, 84.7% were scored, 43.7% of them with the full text and 56.3% on the abstract alone (per-preprint median share with the full text 44%). The other citations were not checked: 6.9% cite a reference that was not found, 4.9% one without an abstract, and 3.4% are citations of web pages, methods citations, fragments or text that is not a sentence.

### S2 Model input and prompts

For each citation, the model gets one prompt through the llama.cpp server and gives its probability of yes to the question at its end. The prompt is given below word for word, with the parts filled in for each citation in braces:

```
TASK: check whether a cited reference supports the sentence that cites it.

CITING SENTENCE (the reference under review is number {ref}; ignore the other
```

```
citation markers):
"{claim}"

REFERENCE {ref}:
{entry}

REFERENCE TEXT (abstract or retrieved page for reference {ref}):
{reference text}
```

`{ref}` is 1 whenever the reference’s marker is found in the sentence, since its marker group becomes `[1]`. `{claim}` is the citing sentence, marked and cut as described below, `{entry}` the reference’s entry as the citing paper prints it, and `{reference text}` the abstract followed by the retrieved passages. The question is:

> Does the sentence claim something stronger, broader or more specific than what the reference text shows?

The score is the model’s probability of yes.

The generative models (main text, “Other models”) were given the same citing sentence, entry and reference text, with the rubric below in place of the task line and the question:

```
TASK: judge whether a citation is accurate, that is, whether the cited reference
supports what the citing sentence
cites it for.

The citation is ACCURATE when the citing sentence is consistent with what the
reference reports. A finding the
reference itself attributes to earlier work still counts as accurate.

The citation is INACCURATE when any of these holds:
- CONTRADICT: the citing sentence contradicts a statement made in the reference.
- NOT_SUBSTANTIATE: the reference fails to substantiate all statements the sentence
cites it for.
- IRRELEVANT: there is no information in the reference relevant to the citation.
- OVERSIMPLIFY: the findings of the reference are oversimplified or overgeneralized.
- MISQUOTE: numbers or percentages are misquoted.
- ETIQUETTE: it is unclear what is being cited from the reference (often when several
references are cited
  together).

The reference text below is the reference's abstract and, when its full text was
found, up to ten passages from it
that are closest to the sentence; the rest of the paper is not shown.

[citing sentence, entry and reference text as above]

Reply with your probability, in percent, that this citation is INACCURATE: one
integer from 0 to 100, and nothing
else.
```

The six kinds of inaccurate citation are Citation-Integrity’s labels, with its annotators’ definitions. In the prompt, each item is on one line.

In the citing sentence, the cited reference’s marker group becomes `[1]` and the other groups `[2]`, `[3]` and so on. The sentence is cut after the `[1]` group unless the marker follows the subject or fewer than four words would follow. Full text under 2,000 characters is not used. The cut-off, below which citations are listed as no problem found, is set so that 10% of the labelled inaccurate citations fall below it: 0.331 for citations read with passages and 0.389 for citations read on the abstract alone, which score higher.

The report shows a probability in place of the raw score. With $x$ the log-odds of the raw score, a logistic fit of the labels on the 2,222 citations read with passages gives $\text{logit}(p) = 1.549x - 0.225$, and a second fit, on the 2,205 citations read on the abstract alone, nearly all with the passages hidden, gives $\text{logit}(p) = 0.893x - 0.717$. A raw score of 0.8 becomes 0.87 with passages and 0.63 on the abstract alone. For the comparison with the labels in the main text, the fits were made again without each citation’s own cited paper, in five folds of the 80 cited papers over 20 random groupings.

### S3 Benchmark sets

SciCiteVal [2] tests the score outside biomedicine, on artificial errors. It holds 302 correct citation contexts; 302 incorrect ones, each a correct context with a number changed, its meaning reversed, unmentioned information added, a concept changed or its wording replaced by tortured phrases, with the same evidence passage; and 430 unrelated ones, each a real citation paired with an unrelated paper’s text. The model, question, server settings and cut-off are the pipeline’s. The input is the context with its own numeric markers removed and `[1]` added at its end, the evidence passage as the reference text, and no reference entry, since the set gives none. The evidence passage is given, so CiteTriage’s retrieval is not part of the test, and the contexts are paragraphs where CiteTriage normally reads one sentence. The errors were written for the set, so the results show how far the score carries, and they do not measure accuracy on real citations.

Table 1: d3-mini’s score on SciCiteVal: AUC against the 302 correct contexts, with 95% intervals by evidence passage, and the share flagged at the cut-off, 0.33.

| Class | n | AUC vs Correct | Flagged at the cut-off |
| --- | --- | --- | --- |
| Incorrect, all | 302 | 0.781 (0.750–0.810) | 79% |
| Change Number | 42 | 0.890 (0.843–0.933) | 95% |
| Opposite | 58 | 0.891 (0.837–0.928) | 93% |
| Add Unmentioned Information | 20 | 0.796 (0.707–0.874) | 75% |
| Change Concept | 143 | 0.772 (0.732–0.808) | 78% |
| Tortured Phrases | 39 | 0.523 (0.452–0.604) | 51% |
| Unrelated | 430 | 0.997 (0.995–0.999) | 100% |
| Correct (false flags) | 302 | | 40% |

The score separates unrelated text almost perfectly and changed numbers and negations well. It does worse on changed concepts and does not separate tortured phrases at all (AUC 0.52); we have not read those 39 contexts to see whether they change the meaning. RefVerifier also ran the first 100 rows (50 correct, 50 incorrect) with the evidence given. On them our AUC is 0.807, and our cut-off catches 40 of 50 incorrect contexts for 16 false flags. RefVerifier gives a verdict for each item, so it can be compared with our ranking only at its own numbers of false flags. Counting “Not Supported” as a flag, it catches 20 of 50 for 3 false flags; counting anything short of “Supported”, 49 of 50 for 30. At the same numbers of false flags we catch 15 and 48 of 50. On 50 items the two cannot be told apart. The cut-off was set to pass 10% of inaccurate biomedical citations, and on SciCiteVal it flags 40% of the correct contexts, so it would need to be set again for another field.

SciFact [3] is biomedical, with claims written by annotators against a cited abstract. We scored all 340 pairs of claim and cited abstract for its 300 development claims. A pair is Supported if the abstract holds evidence for the claim, Refuted if it holds evidence against it, and NEI (not enough information) if it holds neither. The input is the claim with `[1]` added at its end, the abstract as the reference text and the paper’s title as the reference entry, scored as CiteTriage scores a citation. The cut-off is the abstract-only one, 0.39, since the input is an abstract. Each claim is a single statement written for the set, so the SciFact results do not measure accuracy on real citations either.

Table 2: d3-mini’s score on SciFact dev: AUC against the Supported pairs, with 95% intervals by claim, and the share flagged at the abstract-only cut-off, 0.39.

| Class | n | AUC vs Supported | Flagged at the cut-off |
| --- | --- | --- | --- |
| Refuted | 71 | 0.907 (0.864–0.944) | 93% |
| NEI | 131 | 0.937 (0.907–0.963) | 97% |
| Refuted and NEI | 202 | 0.927 (0.897–0.953) | 96% |
| Supported (false flags) | 138 | | 28% |

RefVerifier ran the first 100 items (45 Supported, 55 Refuted or NEI). On them our AUC is 0.934, and the cut-off catches 54 of 55 for 8 false flags. Counting “Not Supported” and “NEI” as flags, RefVerifier catches 53 of 55 for 5 false flags with the gold evidence sentences as input, and 51 of 55 for 5 with the passages it finds itself; at 5 false flags we catch 50 of 55. Counting anything short of “Supported”, it catches 54 or 55 of 55 for 31 and 33 false flags, as we do at the same counts. On 55 items the two cannot be told apart, with the whole abstract as our input. SciFact is the easier of the two sets, since each claim is a single statement and the abstract either holds the evidence or plainly does not.

SCitance [4] is built like SciFact, but from real citing sentences. The Supported claims are citing sentences as written, and the Refuted ones are negations of them written by GPT-3.5, so its inaccurate citations are a language model’s negations; RefVerifier notes that such explicit negation cues inflate its scores. The 649 claims of its three splits give 682 pairs of claim and cited abstract (251 Supported, 251 Refuted, 180 NEI), scored as for SciFact but with no reference entry, since the set’s title field holds the abstract’s first sentence.

Table 3: d3-mini’s score on SCitance: AUC against the Supported pairs, with 95% intervals by claim, and the share flagged at the abstract-only cut-off, 0.39.

| Class | n | AUC vs Supported | Flagged at the cut-off |
| --- | --- | --- | --- |
| Refuted (LLM negations) | 251 | 0.814 (0.777–0.849) | 93% |
| NEI | 180 | 0.848 (0.809–0.882) | 96% |
| Refuted and NEI | 431 | 0.828 (0.793–0.861) | 94% |
| Supported (false flags) | 251 | | 55% |

The three splits agree (AUC 0.80 dev, 0.83 train, 0.84 test). The AUC is lower than on SciFact, 0.83 against 0.93, and the cut-off flags more than half of the correct citing sentences. A citing sentence often says more than the one claim the abstract supports, so the model reads more of them as going beyond the abstract. RefVerifier ran 100 items of the test split (35 Supported, 65 Refuted or NEI). On them our AUC is 0.836, and the cut-off catches 62 of 65 for 22 false flags. Counting “Not Supported” and “NEI” as flags, RefVerifier catches 51 to 57 of 65 for 11 to 14 false flags, depending on whether it reads the gold evidence or the passages it finds; at those numbers of false flags we catch 54 to 58. Counting anything short of “Supported”, it catches 64 or 65 of 65 for 30 or 31 false flags, and we catch 64. On SCitance too, the two cannot be told apart.

RefVerifier also ran 100 citations of Citation-Integrity’s test split, reading the passages it finds or the whole cited paper. Ninety of them are among the test citations CiteTriage extracted and scored once (30 labelled inaccurate); on them our AUC is 0.764. We compared each RefVerifier setting with as many citations taken from the top of our ranking as it flags. Counting “Not Supported” and “NEI” as flags, RefVerifier flags 21 to 43 and catches 12 to 20 of the 30, and our ranking catches 16 to 25. Counting anything short of “Supported”, it flags 62 to 78 and catches 28 or 29, and we catch 26. On 90 citations the two cannot be told apart.

#### S4 Other models

Table 4 gives every model’s AUC on the labelled citations, its change against d3-mini paired on the same citations, and its time or cost per citation, as drawn in the main text’s Figure 3.

Table 4: Every model on the 2,225 labelled citations (Sonnet 5.5: 2,224): AUC and the change against d3-mini, with 95% intervals from resampling the 80 cited papers. Time: seconds per citation on the author’s graphics card; KnowLine 4B and GLiDE 9B ran in their makers’ code and were timed on 100 other citations. Cost: dollars per citation at list price. d3-edge and d3-lite rank irrelevant citations last.

| Model | Kind | AUC | Change against d3-mini | Time or cost per citation |
| --- | --- | --- | --- | --- |
| d3-edge (0.6B) | decision | 0.348 (0.324–0.373) | −0.455 (-0.493 to −0.418) | 0.03 s |
| d3-lite (0.8B) | decision | 0.327 (0.303–0.350) | −0.476 (-0.513 to −0.439) | 0.05 s |
| d3-nano (2.2B) | decision | 0.649 (0.625–0.673) | −0.154 (-0.181 to −0.127) | 0.08 s |
| d3-mini (4.5B, shipped) | decision | 0.803 (0.784–0.823) | | 0.18 s |
| KnowLine 4B | decision | 0.797 (0.778–0.816) | −0.005 (-0.018 to +0.007) | 0.8 s |
| d3-flash (8.4B) | decision | 0.809 (0.789–0.829) | +0.006 (-0.004 to +0.017) | 0.28 s |
| GLiDE 9B | decision | 0.815 (0.798–0.834) | +0.013 (+0.001 to +0.025) | 2.1 s |
| d3 27B | decision | 0.832 (0.815–0.849) | +0.029 (+0.016 to +0.041) | 1.08 s |
| GLiDE 27B | decision | 0.826 (0.808–0.842) | +0.023 (+0.006 to +0.038) | $0.00004 |
| Qwen3.8-27B, reasoning off | generative | 0.749 (0.728–0.771) | −0.054 (-0.075 to −0.034) | 1.7 s |
| Qwen3.8-27B, low effort | generative | 0.806 (0.791–0.822) | +0.004 (-0.014 to +0.020) | 18.7 s |
| Qwen3.8-2.4T-A95B, low effort | generative | 0.818 (0.800–0.836) | +0.015 (-0.004 to +0.034) | $0.0061 |
| Claude Sonnet 5.5, high effort | generative | 0.820 (0.802–0.840) | +0.017 (-0.002 to +0.038) | $0.0085 |

The d3 27B, the model with the largest gain, was also read once on the held-out test split: AUC 0.815, 0.043 (0.013 to 0.072) above d3-mini on the same 555 citations.
